# Nudix Hydrolase 10/11 (NUDT10/11) modulates epidermal homeostasis and interacts with IQGAP1 and PTPN13 in skin keratinocytes

**DOI:** 10.64898/2026.12.03.770994

**Authors:** Tuan Khang Huynh, Adway Kadam, Zahra Kardan, Ali Taqvi, Sampath Kumar Loganathan

**Author notes:** **Correspondence:** Sampath Kumar Loganathan, Cancer Research Program, RI-MUHC, 1001 Decarie Boulevard, Montreal, QC, Canada H4A 3J1.

## Abstract

The maintenance of epidermal homeostasis requires the precise control of keratinocyte proliferation, terminal differentiation, and immune quiescence. Disruption of these tightly regulated networks compromises barrier integrity and drives hyperproliferative and inflammatory skin diseases. Here, we identify Nudix hydrolase 11 (NUDT11), a diphosphoinositol polyphosphate phosphohydrolase, having non-canonical role as a critical intracellular protein regulating keratinocyte homeostasis. Consistent with this role, *in vivo* mosaic CRISPR-Cas9 targeting of Nudt11 during embryonic development causes skin edema and acute early mortality. Utilizing CRISPR-Cas9-mediated gene disruption and stable wild-type rescue models in primary murine keratinocytes, we demonstrate that Nudt11 deficiency drives accelerated cellular proliferation and hyperactivation of the epidermal growth factor receptor (EGFR) signaling axis. Co-immunoprecipitation coupled with mass spectrometry revealed that NUDT11 physically associates with two regulatory nodes: the cytoskeletal and cell-adhesion scaffold IQGAP1, and the protein tyrosine phosphatase PTPN13. Transcriptomic profiling (RNA-seq) demonstrated that Nudt11 loss triggers compromised epidermal differentiation program (including Krt15, Krt14 and Spink5). Ectopic re-expression of wild-type Nudt11 faithfully rescued epidermal differentiation transcriptomic defects. These findings establish NUDT11’s non-canonical role in linking cytoskeletal architecture with proliferative checkpoints to maintain normal epidermal barrier function.

## INTRODUCTION

The maintenance of epidermal homeostasis and barrier integrity requires precise spatiotemporal control of signaling cascades to balance keratinocyte proliferation with terminal differentiation ^1^. Head and neck squamous cell carcinoma (HNSCC), which arises from the mucosal epithelium of the oral cavity, oropharynx, hypopharynx, and larynx^2^, exemplifies this principle: it is a disease driven by the progressive acquisition of cell-intrinsic alterations that disable apoptotic checkpoints, override differentiation programs, and co-opt proliferative and invasive signaling networks. With over 890,000 new cases and approximately 450,000 deaths annually, HNSCC ranks among the most prevalent and lethal cancers globally, yet the molecular underpinnings of its proliferation, differentiation and invasive behavior is not completely understood ^3^.

At the genomic level, HNSCC is characterized by extensive mutational heterogeneity. Comprehensive profiling by The Cancer Genome Atlas (TCGA) has revealed frequent alterations in canonical regulators of cell cycle progression, cell death, and survival, including TP53, CDKN2A, FAT1, PIK3CA, and NOTCH1, that collectively disrupt core apoptotic and proliferative circuitry ^4,5,6^. However, these well-characterized drivers account for only a fraction of the biological diversity seen across HNSCC tumors. A large portion of somatic mutations are low-frequency “long-tail” events, individually rare but recurrent across the patient population. Our understanding of these “long tail” genes’ functional contributions to cell death evasion and oncogenic signaling are currently emerging ^7,8,9^. The extensive mutational heterogeneity of HNSCC makes it difficult to develop treatments that work for most patients, highlighting the need to thoroughly investigate molecular and cellular mechanisms of these poorly understood drivers to identify shared targets for new therapies ^3^.

To address this gap, previously, we conducted an *in vivo* CRISPR-Cas9 functional screen targeting 454 such long-tail genes in epithelial tissue, identifying 15 candidate tumor suppressors ^7^. Among these was Nudix hydrolase 11 (Nudt11 or Nudt10, as they share similar sequences). Mutations or deletions of Nudt11 are only found in approximately 2–4% of HNSCC cases at a low-frequency but may carry biologically significant implications due to their potential impact on tumor biology (Cancer Genome Atlas Network, 2015) ^5^. Nudt11 is a phosphohydrolase encoded on chromosome Xp11.23 that belongs to the evolutionarily conserved NUDIX superfamily ^10^ ^11^. NUDIX enzymes hydrolyze diverse substrates including nucleoside phosphates, inositol polyphosphates, and RNA caps ^12^. NUDIX family members were shown to play a role in cancer by regulating proliferation, evasion of apoptosis, and metabolic reprogramming ^13^. Within this family, Nudt11 belongs to the diphosphoinositol polyphosphate phosphohydrolase (DIPP) subgroup, preferentially cleaving β-phosphate groups from diphosphoinositol polyphosphates such as PP-InsP5. Through this activity, Nudt11 regulates the intracellular availability of inositol pyrophosphates, a class of high-energy second messengers with direct relevance to cell fate decisions ^14,15,16^. Inositol pyrophosphates, including IP7 and IP8, are present in all eukaryotic cells and are involved in a wide range of cellular functions including apoptosis, vesicle trafficking, DNA repair, cell cycle regulation, and insulin sensitivity ^17^. Mechanistically, 5-IP7 has been shown to suppress Akt translocation from the plasma membrane to the cytoplasm, thereby attenuating pro-survival PI3K–Akt signaling, a pathway critically dysregulated in HNSCC ^18^. By degrading these pyrophosphate second messengers, Nudt11 thus has the potential to modulate cell survival.

Despite extensive biochemical profiling of the family, several members remain completely uncharacterized *in vivo*, including the orphan gene Nudt11 (and its highly homologous paralog Nudt10). Until now, no physiological function or protein-protein interactome has been assigned to Nudt11 in mammalian tissue development or homeostasis. Here, we employ CRISPR-Cas9-mediated gene editing to model Nudt11 loss and overexpression in keratinocytes and systematically characterize the consequences for cell proliferation and keratinocyte differentiation. Through Nudt11-associated transcriptomic and proteomic interactome profiling via RNA sequencing and mass spectrometry, we reveal that Nudt11 functions as a cell-autonomous suppressor of EGFR signaling. We propose a previously uncharacterized non-canonical regulatory role for Nudt11 that could be dysregulated in HNSCC patients carrying these mutations.

## 2. MATERIALS AND METHODS

### 2.1. Generation of Nudt11 Knockout and Overexpression Keratinocyte Cell Lines

*CRISPR/Cas9-Mediated Knockout:* For gene knockout, cells were transduced with lentiviral vectors based on the lentiCRISPR v2 backbone (Addgene #52961), which encodes Cas9 and single-guide RNAs (sgRNAs) targeting the exons of Nudt11. sgRNAs were designed using the CHOPCHOP online tool and selected based on high predicted cutting efficiency and minimal off-target effects. Four sgRNAs were cloned using BsmBI sites and validated by Sanger sequencing using TIDE primers (**Supplementary Table 1**).

*Overexpression Constructs:* For overexpression studies, the full-length coding sequence of mouse Nudt11 (wildtype or mutant) was codon optimized and ordered as gblocks (**Supplementary Table 2**). The gblocks were amplified by PCR and cloned into a modified lentiCas9-Blast backbone (Addgene # 52962). Cas9 was removed and Nudt11 gblocks were cloned in its place (construct 2 – Figure 1A-B), under the control of the EF1α promoter. Constructs were tagged with a C-terminal 3×HA epitope to facilitate detection and immunoprecipitation.

**Figure 1:**
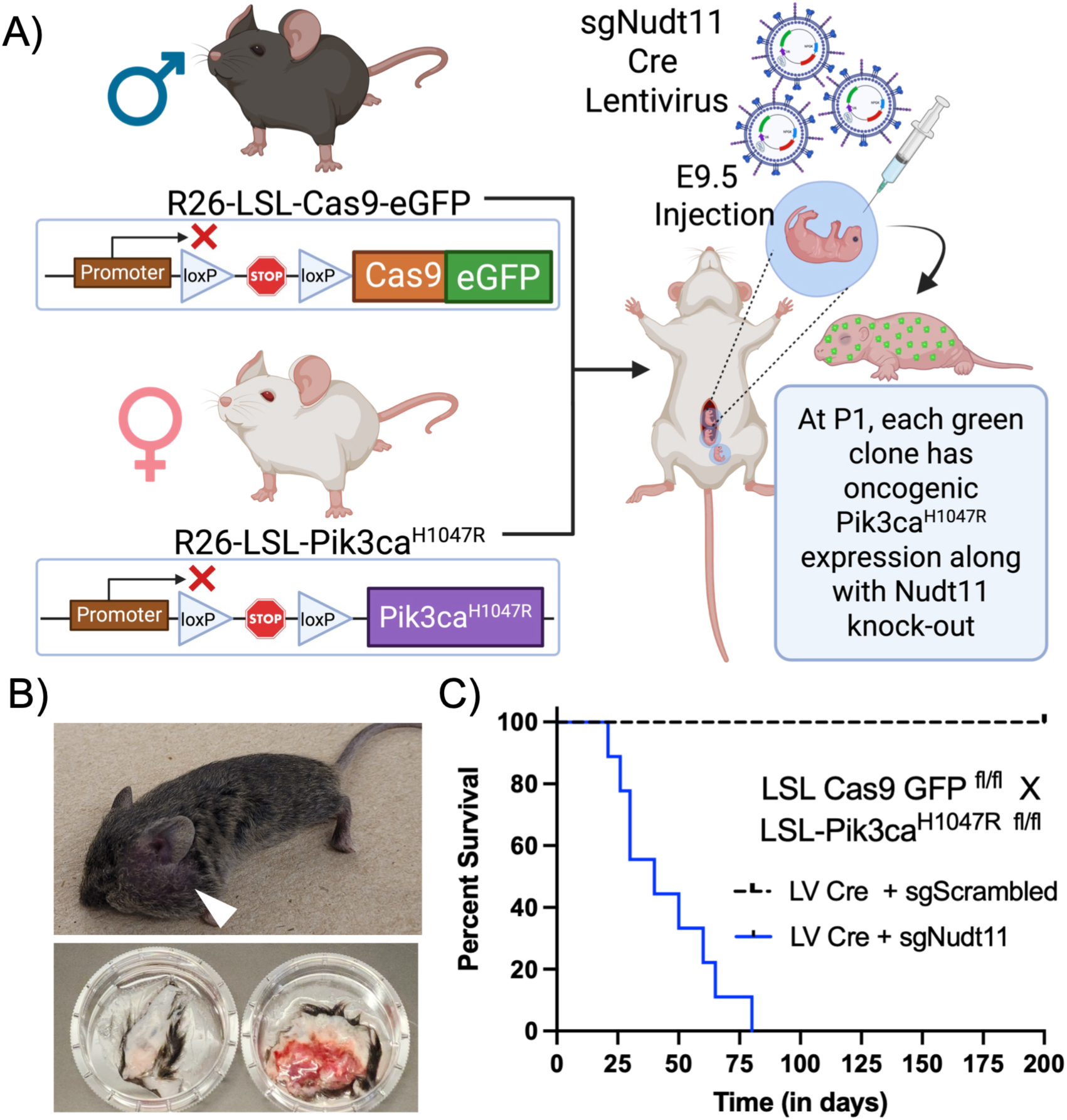
*In vivo* somatic ablation of *Nudt11* coupled with oncogenic *Pik3ca* induces skin edema and early mortality. **(A)** Schematic representation of the *in utero* (E9.5) somatic CRISPR/Cas9 editing strategy. Lentivirus delivering Cre recombinase and *sgNudt11* was injected into R26-LSL-Cas9-eGFP; R26-LSL-Pik3ca^H1047R^ conditional mice to generate mosaic green clones expressing oncogenic *Pik3ca* and lacking *Nudt11* in the developing epithelia. **(B)** Representative gross images of experimental mice. The *Nudt11*-targeted cohort exhibits pronounced early-onset edema (arrowhead) and severe developmental abnormalities compared to controls. Bottom panel shows representative images comparing the normal underlying skin of WT mice to the highly edematous cutaneous tissue harvested from Nudt11 KO mice. **(C)** Kaplan-Meier survival curve demonstrating rapid, early mortality in the LV Cre + *sgNudt11* cohort compared to mice receiving a scrambled sgRNA control.

*Lentiviral Packaging and Transduction:* Lentiviruses were generated in HEK293T cells via PEI-mediated co-transfection with packaging plasmids psPAX2 and pMD2.G (Addgene# 12260 and 12259). Viral supernatant was collected at 48 and 72 hours, filtered (0.45 μm), and concentrated via ultracentrifugation (24,000 RPM, 2 hours, 4°C). Keratinocytes were transduced in the presence of 8 μg/mL polybrene and spin-infected (1100 RPM, 30 minutes, RT) to enhance transduction efficiency.

*Cell Selection:* Nudt11-KO cells were selected with puromycin (2 μg/mL) and Nudt11 overexpression (wildtype and mutant) cells were selected with blasticidin (2 μg/mL) for 5–7 days to enrich for transduced populations. All lines used were pooled populations rather than clonal isolates to preserve heterogeneity.

### 2.2. Validation of Gene Editing and Overexpression

To validate successful Nudt11 gene editing, genomic DNA was extracted and subjected to TIDE (Tracking of Indels by Decomposition) analysis using Sanger sequencing of the targeted locus. For validation of gene expression changes, RNA was extracted using the EZ-10 Spin Column Total RNA Miniprep Kit (cat # BS1361(SK8655)), and cDNA was synthesized using a cDNA synthesis kit (Wisent Inc – cat # 801-100 XR). Quantitative PCR (qPCR) reactions were set up according to the manufacturer’s protocol with gene-specific primers to confirm Nudt11 knockdown. For over expression, western blotting was performed as described elsewhere and anti-HA antibody was used to detect Nudt11 (**Supplementary Table 3**).

### 2.3 Immunofluorescence

Keratinocyte cells were seeded into Millicell 8-well glass chamber slide (Millipore Sigma). Cells were fixed with 4% paraformaldehyde for 15 minutes at room temperature, then permeabilized using 0.1% Triton X-100 in TBST for 10 minutes. Non-specific binding was blocked with 5% bovine serum albumin (BSA) in TBST for 1 hour at room temperature. Cells were incubated overnight at 4°C with primary antibodies diluted in blocking buffer, followed by incubation with anti-Rabbit Alexa Fluor 555 conjugate (Cell Signalling-cat # 4413S) and Alexa Fluor Phalloidin 488 (Cell Signalling-cat # 8878) for 1 hour at room temperature in the dark. Coverslips were mounted on glass slides ProLong Gold Antifade Mountant with DNA Stain DAPI (Invitrogen– cat #P36941). Stained cells were imaged using a fluorescence microscope.

### 2.4. Western Blotting

Cells were lysed in RIPA buffer (50 mM Tris-HCl pH 7.5, 150 mM NaCl, 1% NP-40, 0.1% SDS, 0.5% sodium deoxycholate) containing protease and phosphatase inhibitors (Roche). Protein concentrations were quantified using the Pierce BCA Protein Assay Kit (Thermo Scientific). Equal amounts (20–40 μg) were resolved by SDS-PAGE and transferred to PVDF membranes (Millipore). Membranes were blocked in 5% BSA and probed overnight at 4°C with primary antibodies (**Supplementary Table 3**). HRP-conjugated secondary antibodies and chemiluminescent detection (ECL) were used for visualization. Band intensities were quantified using ImageJ and normalized to loading controls.

### 2.5. Co-Immunoprecipitation and Mass Spectrometry

To identify potential protein interactors of Nudt11, co-immunoprecipitation (co-IP) was conducted using whole-cell lysates from Nudt11-overexpressing cells and WT-KT cells. Lysates were incubated with anti-HA magnetic beads overnight (Thermo Scientific – cat #88836). Washing steps were carried out according to the manufacturer’s protocol. Magnet-bound complexes were eluted and submitted to the Proteomics Core Facility at the Research Institute of McGill University Health Centre (RI-MUHC) for analysis. Mass spectrometry (MS) was performed using liquid chromatography-tandem mass spectrometry (LC-MS/MS). The resulting raw data were processed and subjected to database searching to identify interacting proteins. Differential analysis was performed between Nudt11 IP and control IP samples using spectral counts and log2 fold changes to identify significant interactors.

### 2.6. RNA Extraction, Real Time-Quantitative PCR (RT-qPCR) and RNA-sequencing

Total RNA was extracted using the RNeasy Mini Kit and quantified using a Nanodrop spectrophotometer. For cDNA synthesis, 1-2 μg of RNA was reverse-transcribed using a commercially available cDNA synthesis kit (Wisent Inc – cat# 801-100 XR). Reactions were set up using the manufacturer’s protocol. RT-qPCR was performed using gene-specific primers (**Supplementary Table 4**), and normalization was done using Gapdh. Fold change in gene expression was calculated using the ΔΔCt method across three biological replicates.

WT KT, Nudt11 KO, and Nudt11-overexpressing cells were cultured in 10 cm dishes and harvested by scraping at 70% confluency. Total RNA was extracted and purified using the RNeasy Plus Mini Kit (Qiagen, Cat. No. 74134) according to the manufacturer’s protocols. RNA sample quantitation, integrity, and purity were evaluated utilizing the Agilent 5400 Fragment Analyzer system; all sequencing samples demonstrated an RNA Integrity Number (RIN) > 9.7. Messenger RNA (mRNA) was isolated via oligo(dT) magnetic bead-based enrichment. Libraries were subsequently prepared and subjected to Illumina sequencing, generating 20 million raw reads per sample. All sequencing experiments were performed in biological duplicate.

### 2.7 Bioinformatic Analysis

Raw sequencing reads were subjected to quality control evaluation using FastQC. Reads were aligned and mapped to the mouse reference genome (mm10) using the STAR aligner. Differential gene expression analysis was conducted with the DESeq2 R package by comparing read counts between the WT KT control and each respective Nudt11 experimental group. Following differential expression profiling, pathway enrichment was evaluated using Gene Set Enrichment Analysis (GSEA). Rather than restricting analysis to threshold-gated DEGs, the complete dataset was pre-ranked based on fold change and statistical significance. Pre-ranked GSEA was utilized to assess the enrichment of Gene Ontology (GO) Biological Process terms (e.g., Epidermis Development and Skin Barrier Establishment) across WT, Nudt11 KO, and WT-ORF rescue conditions. Pathway alterations were quantified and visualized using Normalized Enrichment Scores (NES) and leading-edge gene subset analysis.

### 2.8 Proliferation assay using live-cell imaging Incucyte SX5

Approximately 2,500 cells were seeded into 96-well plate and allow to adhere overnight. The next day, cells were incubated with DMEM F12 (Wisent Inc. – cat #319-075 CL) without serum along with hydroxyurea (Millipore Sigma – cat #H8627-1G) (final concentration = 0.075mM) for 24 hours to synchronize all cells at S phase. Cells were then released by replacement with regular media and submitted to Incucyte SX5 machine (Sartorius) where images were captured every 6 hours for up to 96 hours. For each cell line, the total of 5 replicates were done. Image analysis were conducted by the Incucyte software to measure the confluency of each well over time.

### 2.9. In Vivo Mouse Experiments

*Mouse Breeding Strategy:* All *in vivo* studies were conducted at the RI-MUHC animal facility under approved protocols in compliance with the Canadian Council on Animal Care (CCAC) guidelines (CCAC, 2009). The animals used in this study were R26-LSL (loxP-STOP-loxP) Pik3ca^H1047R/+^ mice (Gt(ROSA)26Sor^tm1(Pik3ca*H1047R)Egan^ in a clean FVBN background kindly provided by Egan S, SickKids) ^19^ and R26-LSL-Cas9-GFP (#026175 in C57/Bl6 background) ^20^ from Jackson laboratories. Upon the introduction of Cre recombinase via lentiviral injection, the STOP cassette was excised, allowing for the transcription of Cas9, GFP, and Pik3ca^H1047R^. Genotyping was performed by PCR using genomic DNA prepared from mouse ear punches according to standard procedures ^21^.

*Ultrasound-Guided in Utero Lentiviral Injection:* To deliver the CRISPR-Cre system in vivo, pregnant mice were subjected to ultrasound-guided in-utero injections at embryonic day 9.5 (E9.5). The surgery was performed under general anesthesia using isoflurane (3%) and oxygen filtered through a high-efficiency particulate air (HEPA) filter. After open abdominal surgery, each embryo (6–8 per dam) received a lentiviral injection into the amniotic cavity containing 100–500 nL of high-titer virus encoding pLKO-NLS-iCre and sgRNAs targeting *Nudt11* (Construct 1 – Figure 2a). Following surgery, dams were monitored until parturition. Unfortunately, postnatal mice around weaning age developed severe phenotypes, including suborbital edema, anal bleeding, and swelling in the cheek area. Following RI-MUHC’s ethical standards, the mice were humanely sacrificed upon the onset of morbid symptoms.

**Figure 2:**
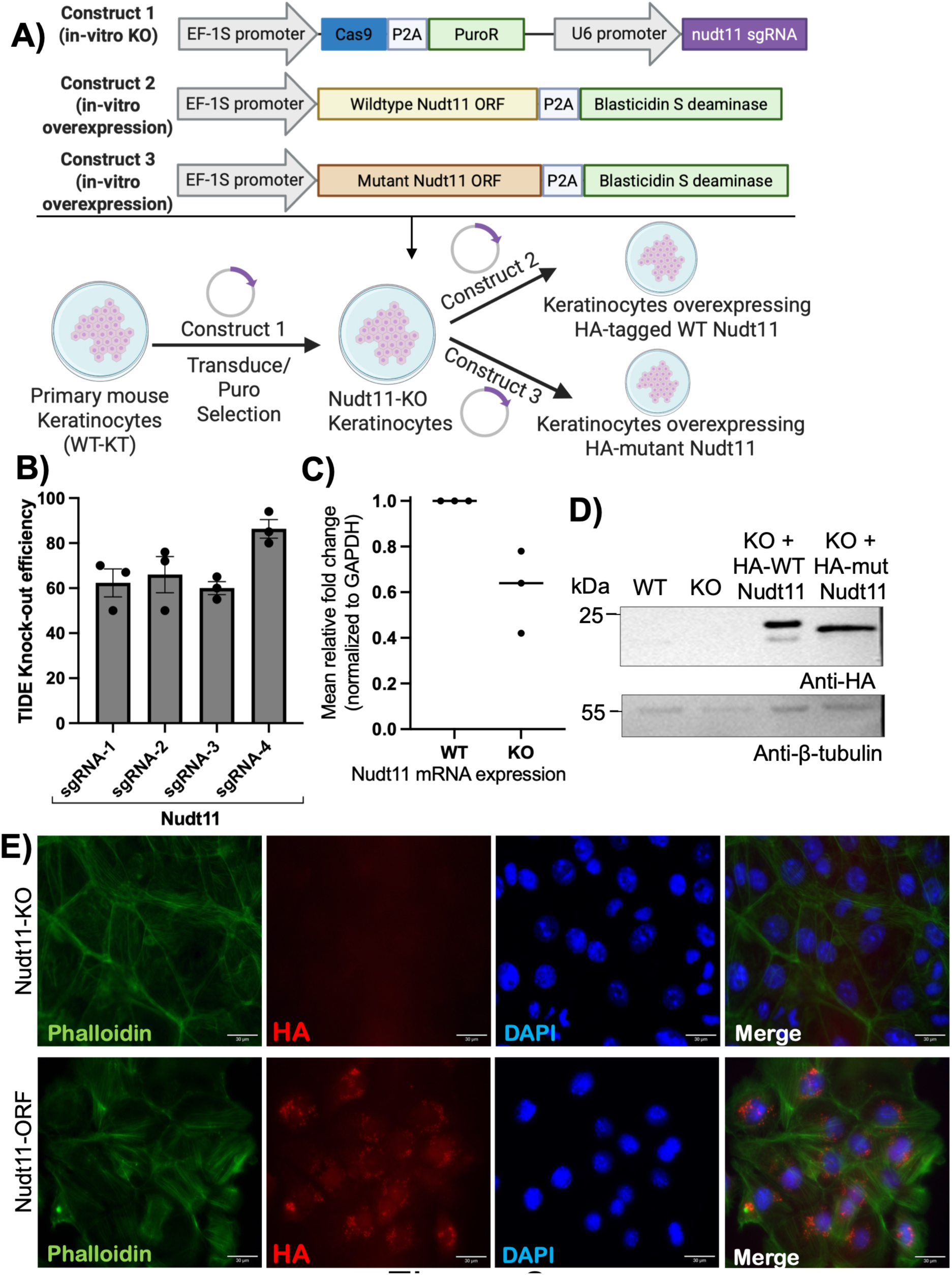
Generation and validation of *in vitro* primary murine *Nudt11* knockout and rescue keratinocyte models. **(A)** Schematic of the lentiviral constructs used for CRISPR-mediated *Nudt11* knockout (Construct 1) and stable overexpression of HA-tagged wild-type (WT, Construct 2) or mutant (Construct 3) *Nudt11* open reading frames (ORFs) in primary mouse keratinocytes. **(B)** TIDE analysis quantifying the knockout efficiency of four independent *sgNudt11* sequences. **(C)** RT-qPCR validation of *Nudt11* mRNA depletion in the knockout (KO) keratinocytes. **(D)**Western blot confirmation of HA-tagged WT and mutant Nudt11 ectopic expression in the respective rescue lines. **(E)**Representative immunofluorescence images of KO and WT-rescue keratinocytes stained for HA (red), Phalloidin (green, marking F-actin), and DAPI (blue, nuclei), confirming cellular expression and proper localization. Scale bar = 30 µm.

### 2.10 Statistics and reproducibility

All quantitative data are expressed as the mean ± SD. Differences between groups were calculated using several statistical tests such as Wilcoxon Matched-paired signed rank test, 1-way ANOVA, 2-Way ANOVA using Dunnet’s Multiple Comparison Test, Linear Regression modelling, and Log-Rank (MantelCox) statistical test using Prism 10.3.1 (GraphPad software). P < 0.05 denotes significance. All figures for schematics were made using BioRender.com website with license.

## RESULTS

### 3.1 *In vivo* Disruption of *Nudt11* with Oncogenic *Pik3ca* Drives Early-Onset Morbidity

To assess the physiological consequences of *Nudt11* loss *in vivo* and its potential cooperation with established oncogenes in head and neck squamous cell carcinoma (HNSCC), we employed an ultrasound-guided *in utero* lentiviral delivery system targeting embryonic day 9.5 (E9.5) mouse embryos ^7,22^ (**Figure 1A**). We utilized a genetically engineered C57BL/6 mouse model harboring conditional Cas9 ^20^ and oncogenic *Pik3ca*^H1047R^ alleles at the *Rosa26* locus ^19^. Under isoflurane anesthesia, pregnant dams underwent high-resolution ultrasound imaging to guide the injection of lentiviral vectors (100–500 nL) directly into the amniotic cavity. The lentivirus co-expressed Cre recombinase and *Nudt11* targeting sgRNAs, triggering simultaneous Cas9 mediated *Nudt11* disruption and oncogenic *Pik3ca* activation in the surface ectoderm.

Successful lentiviral transduction of the epithelial stem cell layer was confirmed by green fluorescence in the skin of newborn pups (**Figure 1A**). Whereas control littermates developed normally, Nudt11-targeted neonates exhibited severe generalized subcutaneous edema and early perinatal lethality, localized predominantly to the cheek and periorbital regions (**Figure 1B**). Because this acute perinatal edema caused rapid mortality and severe tissue fragility, intact postnatal skin lesions could not be harvested for conventional histological sectioning; nevertheless, the macroscopic phenotype points to a critical, non-redundant role for Nudt11 in maintaining embryonic epidermal integrity and fluid homeostasis. To assess dose-dependency, we administered a reduced lentiviral titer, evidenced by sparse, localized regions of epidermal fluorescence. Although this lower viral load correlated with a decreased penetrance of the edematous phenotype, the resulting morbidity remained. Consequently, regardless of the initial viral dose, all affected mice reached humane endpoints and required euthanasia prior to three months of age (**Figure 1C**). Because this severe early-onset morbidity necessitated euthanasia prior to the typical latency period required for oncogenesis, we could not definitively classify *Nudt11* as a classical *in vivo* tumor suppressor in this specific model. Therefore, to isolate the cell-autonomous role of Nudt11 and dissect its underlying molecular mechanisms without the confounding factors of systemic developmental lethality, we transitioned to stable *in vitro* keratinocyte models.

### 3.2 Generation and Validation of *Nudt11* Knockout and Overexpression Keratinocyte Populations

To elucidate the specific biological functions of Nudt11, we engineered murine keratinocyte cell populations with stable knockout (KO) and overexpression (OE) of *Nudt11* via lentiviral transduction. To better recapitulate *in vivo* cellular diversity and ensure that any downstream phenotypic effects were robust across a diverse cellular background, we utilized pooled populations. To generate the KO model, we transduced cells with a lentivirus expressing CRISPR-Cas9 and sgRNAs targeting the early exons of *Nudt11* (**Construct 1 - Figure 2A**). Conversely, overexpression was achieved by lentiviral delivery of an HA-tagged wild-type or catalytically dead mutant *Nudt11* coding sequence under the control of a constitutively active promoter (**Construct 2 & 3 – Figure 2A**). Tracking of Indels by Decomposition (TIDE) analysis confirmed an editing efficiency ^23^ between 50-85% in the KO pool for each sgRNA (**Figure 2B**), with sgRNA 4 being the highest. The majority of induced indels in sgRNA 4 predicted to cause functional frameshifts (**Supplementary Figure S1**). Subsequent experiments used this line named as Nudt11-KO. As the Nudt11 antibodies are limited and had high non-specificity in mouse KTs, transcript-level validation via RT-qPCR was utilized. Approximately 40-50% reduction in *Nudt11* mRNA in KO populations compared to the parental WT-KT cell line was observed (**Figure 2C**).Correspondingly, Western blot analysis confirmed robust HA-Nudt11 protein expression in the OE populations (**Figure 2D**).

### 3.3 Nudt11 Localizes to the Nucleus in Keratinocytes

To determine the subcellular localization of Nudt11, we performed immunofluorescence staining on the HA-Nudt11-overexpressing keratinocytes. Fluorescence microscopy revealed a strong, punctate HA signal, where some of them co-localized with DAPI nuclear counterstaining, indicating that Nudt11 is localized to the nucleus, in addition to cytoplasmic staining (**Figure 2E**). Given that Nudt11 is implicated in the metabolism of inositol pyrophosphates, molecules known to influence chromatin architecture and transcriptional regulation^12^, this nuclear localization supports a potential canonical role for Nudt11 in modulating nuclear signaling dynamics and pathways.

### 3.4 The Nudt11 Interactome is Enriched for Cytoskeletal Regulators

To define the molecular mechanisms through which Nudt11 influences keratinocyte biology, we conducted co-immunoprecipitation followed by mass spectrometry (Co-IP/MS) on keratinocytes overexpressing HA-Nudt11 to identify novel protein-protein interactions (**Figure 3A**). After two rounds of Co-IP and 2 rounds of mass spectrometry analysis, data processed via MaxQuant and Perseus pipelines revealed a robust Nudt11 interactome significantly enriched for proteins involved in cytoskeletal regulation (**Figure 3B & Supplementary Data**). Notably, IQGAP1, a multidomain scaffold protein governing actin dynamics and cell motility ^24,25^ was enriched approximately 20-fold compared to the WT-KT parental control. Additionally, PTPN13, a non-receptor protein tyrosine phosphatase implicated in death receptor-mediated apoptosis ^26^, exhibited a 30-fold enrichment (**Figure 3B**). These interactions were independently validated via orthogonal Co-IP coupled with Western blotting, confirming direct physical associations between Nudt11 and both IQGAP1 and PTPN13 (**Figure 3C & D**). To define the structural basis of the novel interaction between Nudt11 and IQGAP1 identified by Co-IP mass spectrometry, we performed *in silico* protein-protein interaction modeling utilizing AlphaFold-Multimer ^27^. The resulting models provided complementary structural insight into the experimentally supported interaction, with the highest-ranking models showing moderate interface confidence (ipTM = 0.62; ranking score = 0.60–0.61) and minimum inter-chain predicted aligned error values of 6.7–8.8 Å. No major steric clashes were detected in the predicted complexes. Structural visualization in ChimeraX identified a putative interaction interface near the WW-domain region of IQGAP1. Notably, four inter-chain hydrogen bonds were consistently observed across three independently generated AlphaFold 3 models, suggesting that these interactions may represent conserved features of the predicted NUDT11–IQGAP1 interface (**Figure 3E**). Together with the Co-IP/mass spectrometry and Western blot validation, these structural predictions support the IQGAP1 WW-domain region as a candidate binding region for NUDT11. The conserved hydrogen-bonding interactions provide a testable structural hypothesis that can be further investigated through targeted mutagenesis and binding or functional assays.

**Figure 3:**
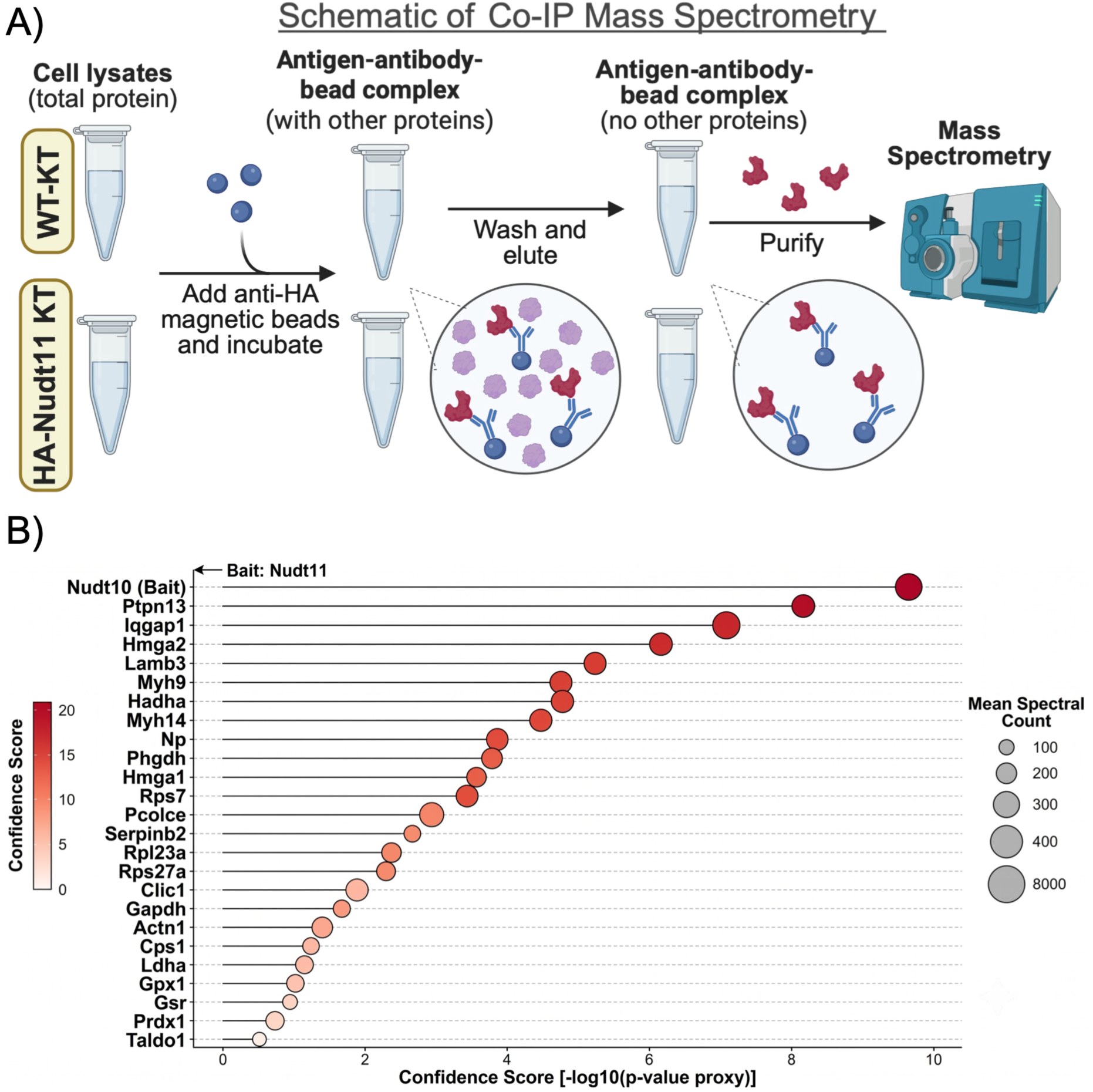
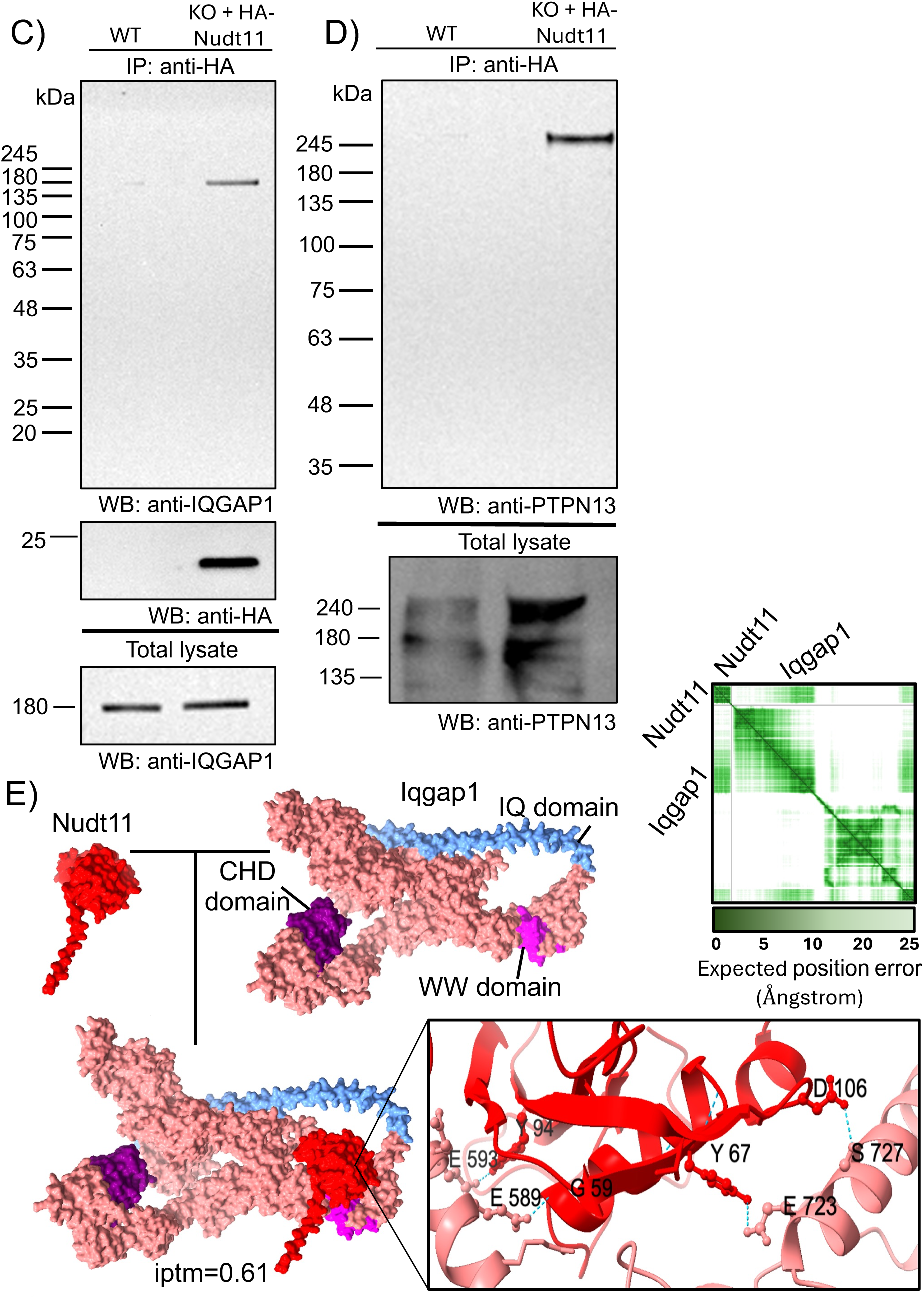
(**A**) Schematic workflow of the Co-Immunoprecipitation (Co-IP) and Mass Spectrometry pipeline used to identify Nudt11 binding partners in WT and HA-Nudt11 overexpressing keratinocytes. **(B)** Mass spectrometry results highlighting significantly enriched interacting proteins, including the scaffold protein Iqgap1 and the non-receptor phosphatase Ptpn13. Nudt11 is also enriched significantly. **(C & D)** Co-IP and Western blot analyses validating the physical interactions between Nudt11, and Iqgap1 as well as Nudt11 and Ptpn13. Immunoprecipitation with an anti-HA antibody confirmed the pull-down of endogenous Iqgap1 and Ptpn13 from total keratinocyte lysates. Western blot for anti-HA antibody shows the successful pulldown of Nudt11. Total lysate blot shows the presence of endogenous Iqgap1 and Ptpn13 in both WT KT and HA-Nudt11 KTs. (**E**) AlphaFold 3 multimer structural modeling complements the experimentally validated NUDT11–IQGAP1 interaction demonstrated by co-immunoprecipitation and Western blotting. The highest-ranking models showed moderate interface confidence (ipTM = 0.62; ranking score = 0.60–0.61) and low minimum inter-chain predicted aligned error (chain-pair PAE_min = 6.7–8.8 Å). The predicted interface localized near the IQGAP1 WW-domain region and contained multiple inter-chain hydrogen bonds (inlet figure), suggesting that this region may contribute to NUDT11 binding. 2D PAE plot shows the domain interaction and position error.

### 3.5 Nudt11 regulates transcriptional networks governing epidermal development and skin barrier formation

To define the global transcriptomic consequences of Nudt11 deletion, we performed whole-transcriptome RNA-sequencing (RNA-seq) on primary WT mouse keratinocytes, Nudt11 KO keratinocytes, and KO keratinocytes rescued with a wild-type Nudt11 open reading frame (WT ORF rescue). Differential expression analysis identified distinct transcriptomic shifts upon Nudt11 deletion, with volcano plots highlighting 104 significantly downregulated and 8 upregulated genes in the primary Nudt11 KO analysis (**Figure 4A and Supplementary Data**), alongside extensive transcriptional rewiring that is successfully reversed in the WT ORF rescue condition (**Figure 4B**). Unsupervised hierarchical clustering of these differentially expressed genes demonstrated that transcripts essential for epithelial function, including *Spink5*, *Krt16*, *Glipr2*, *Ly6a*, and *Sprr1a* ^28^ ^29^, were repressed following Nudt11 loss, but their expression was fully restored upon reintroduction of the WT ORF (**Figure 4C**). Gene Set Enrichment Analysis (GSEA) across Gene Ontology (GO) terms revealed perturbation of pathways required for tissue integrity. Specifically, biological processes including “Positive Regulation of Epidermis Development”, “Keratinocyte Differentiation”, “Skin Epidermis Development”, and “Establishment of Skin Barrier” were heavily suppressed in the Nudt11 KO cells but exhibited sufficient recovery in the WT rescue background (**Figure 4D and Supplementary Figure S2**).

**Figure 4:**
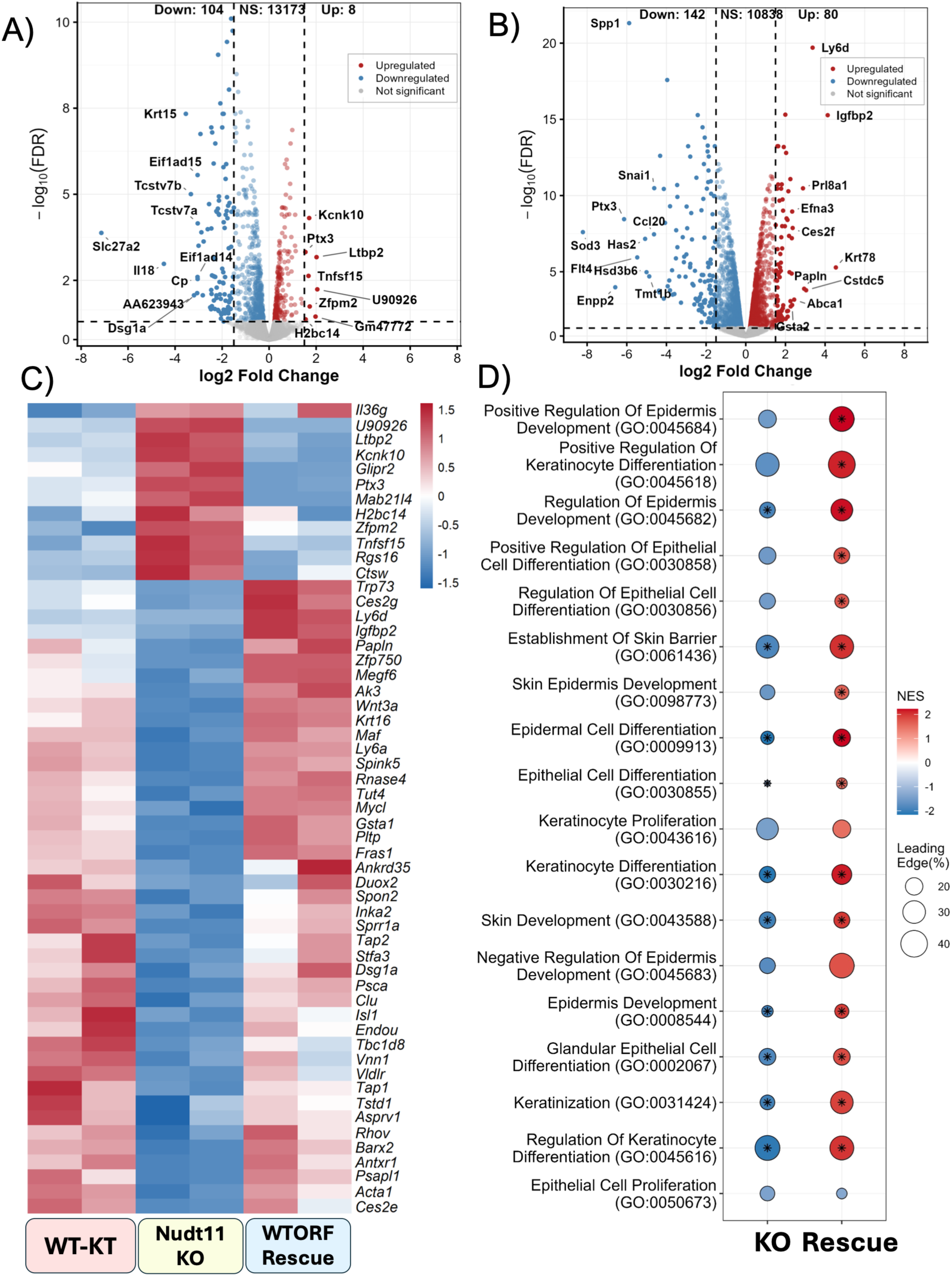
Global transcriptomic profiling reveals that Nudt11 loss induces a significant suppression of epidermal differentiation and barrier genes that is rescued by wild-type Nudt11 expression. **(A)** Volcano plot showing differentially expressed genes (DEGs) between WT keratinocytes (WT-KT) and *Nudt11* knockout (Nudt11 KO) cells, highlighting significant downregulation (blue, 104 genes) and upregulation (red, 8 genes) (FDR < 0.05).**(B)** Volcano plot comparing Nudt11 KO cells to WT-ORF rescue cells, demonstrating transcriptional reversal (142 downregulated, 80 upregulated genes).**(C)** Unsupervised hierarchical clustering heatmap of top differentially expressed genes across WT-KT, Nudt11 KO, and WT-ORF Rescue conditions, illustrating the loss of structural and barrier-associated transcripts (e.g.,*Spink5*, *Krt16*, *Glipr2*) in the KO state and their full restoration upon WT-ORF reintroduction.**(D)** Gene Ontology (GO) Biological Process enrichment analysis (GSEA) represented as a dot plot, showing Normalized Enrichment Scores (NES) and leading-edge percentages for skin development, barrier establishment, and keratinocyte differentiation pathways across KO and Rescue comparisons.

### 3.6 Nudt11 is required for the execution of the keratinocyte differentiation program

We further evaluated the specific impact of Nudt11 on established epidermal cell fate programs. GSEA enrichment plots confirmed a striking negative correlation for both ‘GOBP_EPIDERMIS_DEVELOPMENT’ and ‘GOBP_SKIN_DEVELOPMENT’ gene signatures in the Nudt11 KO cells relative to WT keratinocytes. Overexpression of the Nudt11 WT ORF in the knockout background completely reversed this transcriptomic arrest, yielding strong positive enrichment for both developmental pathways (**Figure 5A & B**). Quantitative expression analysis of critical structural markers validated this defect at the transcript level; counts per million (CPM) for the serine protease inhibitor *Spink5* ^28^, alongside the basal and differentiating keratins *Krt14* and *Krt5*, were significantly depleted in the KO state and rescued to baseline levels by the WT ORF(**Figure 5C**). To contextualize the scale of this differentiation failure, we generated a targeted expression heatmap of the “Skin Development (GO:0043588)” gene set. This analysis illustrated that essential components of the epidermal barrier and cell-cell adhesion networks including *Notch1, Pkp1, Dsp*, *Krt15*, and desmoglein *Dsg1a* were systematically downregulated in the absence of Nudt11 and rescued to wild-type levels by WT ORF expression (**Figure 5D**). Collectively, these global transcriptomic profiles establish that Nudt11 is an indispensable genetic requirement for the activation of the terminal differentiation program and the assembly of the epidermal barrier.

**Figure 5:**
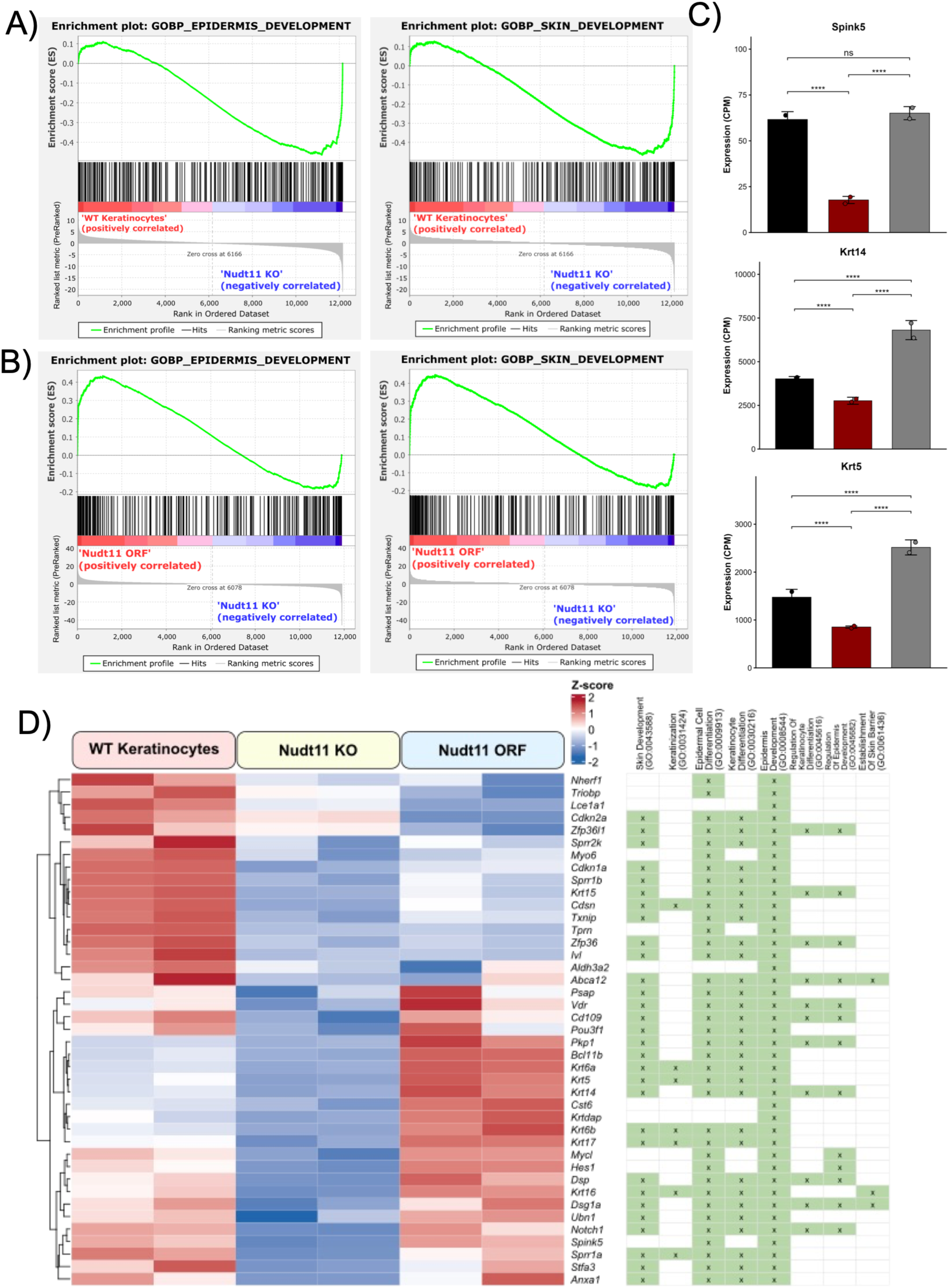
Gene Set Enrichment Analysis (GSEA) of epidermal differentiation and barrier genes across Nudt11 knockout and rescue conditions. (**A**) GSEA enrichment plots for GOBP_EPIDERMIS_DEVELOPMENT and GOBP_SKIN_DEVELOPMENT comparing WT keratinocytes to Nudt11 knockout (Nudt11 KO), showing robust negative correlation (depletion) of developmental gene signatures upon Nudt11 loss. (**B**) GSEA enrichment plots comparing Nudt11 ORF rescue cells to Nudt11 KO cells, demonstrating significant positive enrichment of epidermis and skin development gene sets upon wild-type ORF reintroduction.(**C**) Expression levels (Counts Per Million, CPM) of key epidermal barrier and structural marker genes (Spink5, Krt14, and Krt5) across WT, Nudt11 KO, and rescue conditions, illustrating KO-mediated suppression and full rescue recovery (****p<0.01, ns = not significant). (**D**) Hierarchical clustering heatmap and corresponding GO term matrix of representative differentially expressed transcripts across WT Keratinocytes, Nudt11 KO, and Nudt11 ORF conditions, highlighting coordinate regulation of key pathways including skin development, keratinization, and epidermal differentiation.

### 3.7 Loss of Nudt11 Promotes Keratinocyte Proliferation via EGFR Hyperactivation

In epithelial homeostasis, the failure to initiate terminal differentiation is frequently driven by hyperproliferative signaling cascades ^30^. To assess the functional impact of Nudt11 on keratinocyte growth, we monitored proliferation dynamics utilizing IncuCyte live-cell imaging. *Nudt11*-KO keratinocytes exhibited markedly accelerated proliferation, reaching confluency significantly faster than the wild-type, *Nudt11*-WT-OE and *Nudt11*-mutant OE populations (**Figure 6A**). Given the central role of epidermal growth factor receptor (EGFR) signaling in driving proliferation and actively suppressing terminal differentiation ^31^, combined with our identification of the RTK scaffold IQGAP1 as a Nudt11 binding partner, we hypothesized that the downregulation of differentiation markers observed in the RNA-seq data was a direct consequence of changes in EGFR activity. Western blot analysis of *Nudt11*-KO cells revealed elevated total EGFR protein alongside a marked increase in phosphorylation at tyrosine 1068 (Y1068), a critical autophosphorylation site required for the recruitment of downstream signaling adaptors (**Figure 6B**). The overexpression of Nudt11 did not rescue this phenotype even though there was a slight reduction observed (**Figure 6C**). These findings identify Nudt11 as a novel negative regulator of the EGFR signaling axis, functioning to restrict excessive keratinocyte proliferation, and providing a mechanistic rationale for the severe developmental perturbations observed *in vivo*.

**Figure 6:**
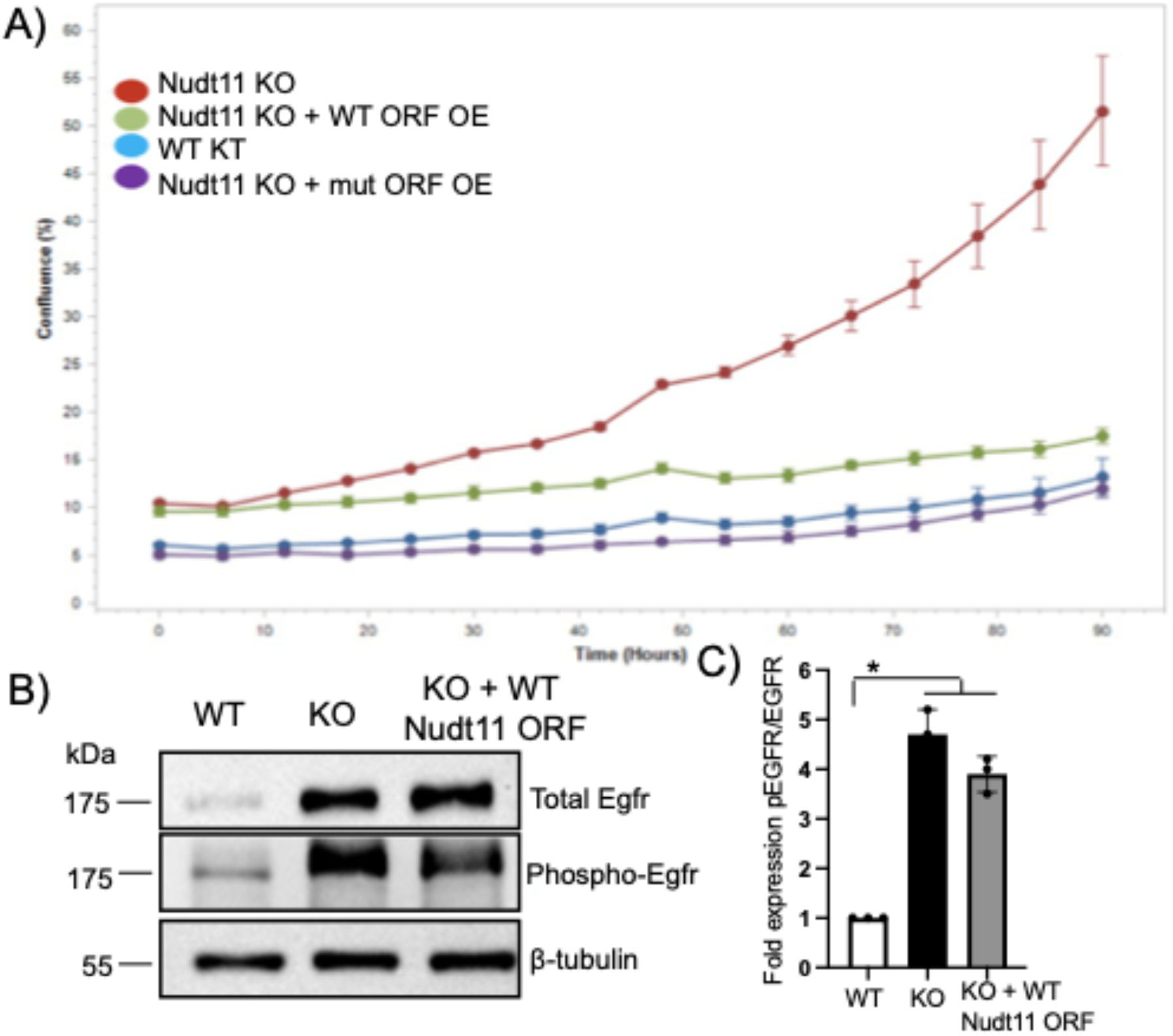
Loss of *Nudt11* drives keratinocyte hyperproliferation via EGFR hyperactivation. **(A)** Continuous live-cell confluence assay comparing the proliferation rates of WT, *Nudt11* KO, WT-rescue, and mutant-rescue keratinocytes over 90 hours. *Nudt11* KO cells exhibit a distinct hyperproliferative advantage that is reversed by Nudt11 ORF. **(B)** Western blot analysis of total EGFR and phosphorylated EGFR (Phospho-EGFR) in WT, KO, and WT-rescue keratinocytes, revealing strong, constitutive EGFR hyperactivation Nudt11-KO. **(C)** Quantification of the ratio of phosphorylated EGFR to total EGFR across the indicated cell lines. Re-expression of HA-Nudt11 slightly reduced both EGFR and p-EGFR levels but was not significant. (*p < 0.05).

## DISCUSSION

This study elucidates a novel non-canonical regulatory role for Nudix Hydrolase 11 (Nudt11) in murine keratinocyte homeostasis and the pathogenesis of head and neck squamous cell carcinoma (HNSCC). Initially, leveraging an *in utero* lentiviral injection model to combine *Nudt11* knockout with *Pik3ca*^H1047R^ overexpression, we observed that concurrent loss of Nudt11 and activation of the PI3K pathway resulted in highly penetrant and eventual morbidity. A limitation of this acute developmental phenotype is that rapid perinatal mortality and tissue fragility precluded histological and immunohistochemical characterization of the cutaneous lesions, as well as direct assessment of dermal–epidermal junction structure. These *in vivo* manifestations, characterized by severe edema, periorbital swelling, and rectal bleeding highlighted a critical, albeit rapid, developmental problems, likely driven by profound skin barrier dysfunction (a phenotype often seen in inflammatory skin conditions such as atopic dermatitis and ichthyosis) (**Figure 1B, bottom panel**), and immune dysregulation, consistent with activation of inflammatory pathways of the epidermis ^32^ ^33^. Inflammatory mediators, such as TNF-α, IL-6, and prostaglandins, can amplify oncogenic signalling, particularly through crosstalk with the PI3K-AKT cascade ^34^. Furthermore, Nudt11 loss may disrupt nucleotide signaling or phosphoinositide metabolism, processes known to regulate the inflammasome and cytokine production in other contexts ^10,12,17^. Although early morbidity precluded longitudinal analysis of tumour formation, the rapid onset of severe phenotypes even in sporadic mosaic Nudt11 knock-out supports the concept that Nudt11 plays a role in regulating not only epithelial proliferation/differentiation but also inflammatory responses that can act as tumour-promoting factors. Further research is needed to understand this interplay between proliferation and inflammatory responses mediated by Nudt11.

We then utilized stable keratinocyte models to uncouple the systemic developmental defects from the cell-autonomous functions of Nudt11. Through these *in vitro* models, we identified the EGFR axis as the central node through which Nudt11 exerts its regulatory influence. The EGFR pathway is a canonical signaling cascade extensively characterized in epithelial cancers, where its hyperactivation contributes significantly to tumor initiation and therapeutic resistance ^35^. Our data demonstrate that Nudt11 functions as a critical molecular brake within this network, dampening EGFR activation. Specifically, Nudt11 deficiency in keratinocytes induced a marked increase in EGFR autophosphorylation at tyrosine 1068. Consequently, this sustained kinase activation could have accelerated keratinocyte growth ^36^ ^37^. Interestingly, whereas wild-type Nudt11 re-expression partially suppressed hyperproliferation and normalized differentiation gene signatures in Nudt11-knockout keratinocytes, elevated total EGFR and phospho-EGFR (Tyr1068) levels persisted. Rather than acting solely as a direct, reversible switch on EGFR phosphorylation, Nudt11 loss may function as an initial priming event and creates a permissive cellular state favoring the selection and fixation of stable adaptive or secondary alterations that sustain EGFR signaling. Once established during clonal expansion, this EGFR-high state could become uncoupled from acute Nudt11 dosage. Therefore, further research is needed to understand this phenomenon.

The precise mechanism by which Nudt11 modulates EGFR signaling likely involves its physical association with key regulatory proteins. We identified two notable Nudt11 interactors embedded within the EGFR axis: PTPN13 and IQGAP1. PTPN13 is an established epithelial tumor suppressor and tyrosine phosphatase whose downregulation disinhibits EGFR signaling ^26^. Conversely, IQGAP1 acts as a pro-oncogenic multidomain scaffold that mediates EGF-induced proliferation ^24^ ^25^. The physical association of Nudt11 with both a phosphatase tumor suppressor and a pro-oncogenic scaffold suggests that Nudt11 operates as a central node, finely tuning kinase activation kinetics. Furthermore, as Nudix hydrolases regulate nucleotide pools and oxidative stress, Nudt11 deficiency may alter intracellular nucleotide metabolism or reactive oxygen species (ROS) levels, potentially perturbing receptor endocytosis or inactivating redox-sensitive phosphatases to prolong EGFR signaling ^38^ ^39^.

Beyond its regulation of proliferation, our transcriptomic analysis positions Nudt11 as an essential gatekeeper of epidermal cell fate and structural integrity. RNA-seq profiling revealed that Nudt11 deletion causes interruption of the terminal differentiation program, systematically repressing critical barrier components including *Spink5*,*Notch1*, basal/suprabasal keratins (*Krt5*, *Krt14*), and desmosomal cadherins (*Dsg1a*) ^29^. A major strength of our primary cell model is the inclusion of the WT ORF rescue condition, which reverted this widespread transcriptomic arrest. This rescue confirms that the failure to initiate these “Epidermis Development” and “Skin Barrier” gene networks is a specific, cell-autonomous consequence of Nudt11 loss rather than a secondary artifact of cell culture. Mechanistically, the profound downregulation of these essential cell-adhesion and barrier-maintenance transcripts provides a highly plausible rationale for the lethal skin edema observed in our *in utero* mosaic knockout model. However, we acknowledge that linking *in vitro* transcriptomics to whole-organism pathophysiology requires caution. Because our molecular profiling was performed in 2D primary keratinocytes, and this study does not include orthogonal *in vitro* barrier function assays (such as 3D organotypic raft modeling) or direct immune-histological validation of these specific structural markers in the edematous E9.5 tissue, the exact mechanics of the *in vivo* barrier disruption remain a hypothesis. Nonetheless, the robust genetic rescue in our model firmly establishes Nudt11 as a previously unrecognized, non-redundant regulator of the epidermal differentiation transcriptome.

In the translational perspective, the current therapeutic HNSCC landscape includes monoclonal antibodies (such as cetuximab) and tyrosine kinase inhibitors targeting EGFR ^40^ ^41^. However, resistance to these agents remains a significant clinical challenge, often driven by the reactivation of pathways or compensatory signalling ^41^. Our findings position Nudt11 as a negative regulator and mimicking its regulatory activity could enhance sensitivity to EGFR inhibitors or prevent pathway reactivation, addressing a significant hurdle in HNSCC treatment. Our findings establish NUDT11 as a possible molecular scaffold essential for normal epidermal architecture and function. Consequently, targeting the NUDT11 signaling axis presents a potential targeted framework for the development of novel therapeutics aimed at fundamentally restoring skin barrier integrity in cancer and treatment-resistant dermatological diseases.

### Limitations and Future Directions

Despite uncovering the novel structural Nudt11-IQGAP1 interface and defining robust transcriptomic shifts following Nudt11 loss, our current study leaves several critical questions open for future exploration. Chiefly, the rapid onset of lethal skin edema in our genetically engineered mice precluded the long-term tracking of these cells. Furthermore, because our ultrasound-guided lentiviral delivery generates a mosaic, clonal knockout, performing reliable immunohistochemistry (IHC) to validate tissue-level structural markers within the fragile, edematous neonatal epidermis is technically challenging. Analyzing single-cell knockout phenotypes *in situ* is exceptionally difficult unless those clones expand into a dense, solid tumor mass. Therefore, future in vivo iterations should utilize tamoxifen-inducible, keratinocyte-specific Cre systems (e.g., K14-CreERT2) to bypass this fatal developmental barrier defect, allowing for the comprehensive study of Nudt11 in adult skin homeostasis and subsequent oncogenesis.

Additionally, the lack of a highly specific endogenous Nudt11 antibody restricted our interaction proteomics and cellular localization studies to HA-tagged constructs, which may be subject to overexpression artifacts. The future development of a validated endogenous antibody or the use of CRISPR knock-in tagging will be essential to map Nudt11 dynamics at native physiological levels. Mechanistically, while our findings place the NUDT11–IQGAP1–PTPN13 complex upstream of keratinocyte differentiation networks and EGFR phosphorylation, the functional hierarchy connecting complex assembly to transcriptional reprogramming and sustained EGFR (Y1068) activation remains inferred and correlative at this stage rather than causally established. Dissecting the direct causal requirement for IQGAP1 and PTPN13 in mediating these downstream phenotypes and determining whether persistent phospho-EGFR arises directly from complex disruption or secondary cellular adaptation, is required in future functional studies. In parallel, orthogonal assays such as 3D organotypic raft cultures are required to physiologically validate the bulk RNA-sequencing barrier and differentiation defects *in vitro*, alongside complementary phospho-proteomic approaches to map the broader unconstrained EGFR signaling network beyond Y1068 autophosphorylation and PTPN13 regulation. Finally, given the profound disruption of keratinocyte fate observed here, retrospective clinical correlation studies examining NUDT11 expression and mutational status in human epidermal pathologies, such as blistering skin disorders or cutaneous squamous cell carcinoma, will be critical to determine its diagnostic relevance and its potential as a predictive indicator of EGFR-inhibitor efficacy.

## Conclusion

This study identifies Nudt11 as an essential structural gatekeeper of epidermal homeostasis, functioning primarily through the IQGAP1-PTPN13 interaction and EGFR signaling axis. Loss of Nudt11 compromises this signaling cascade, resulting in EGFR hyperactivation in primary keratinocytes and lethal skin edema *in vivo* (**Figure 7**). Mechanistically, this unconstrained EGFR signaling drives rapid cellular hyperproliferation while simultaneously disrupting the transcriptomic networks required for terminal differentiation, cell-cell adhesion, and skin barrier formation. Ultimately, these findings expand the biological significance of NUDIX proteins beyond canonical nucleotide metabolism, establishing them as critical, non-redundant structural scaffolds in mammalian signal transduction and tissue architecture.

**Figure 7:**
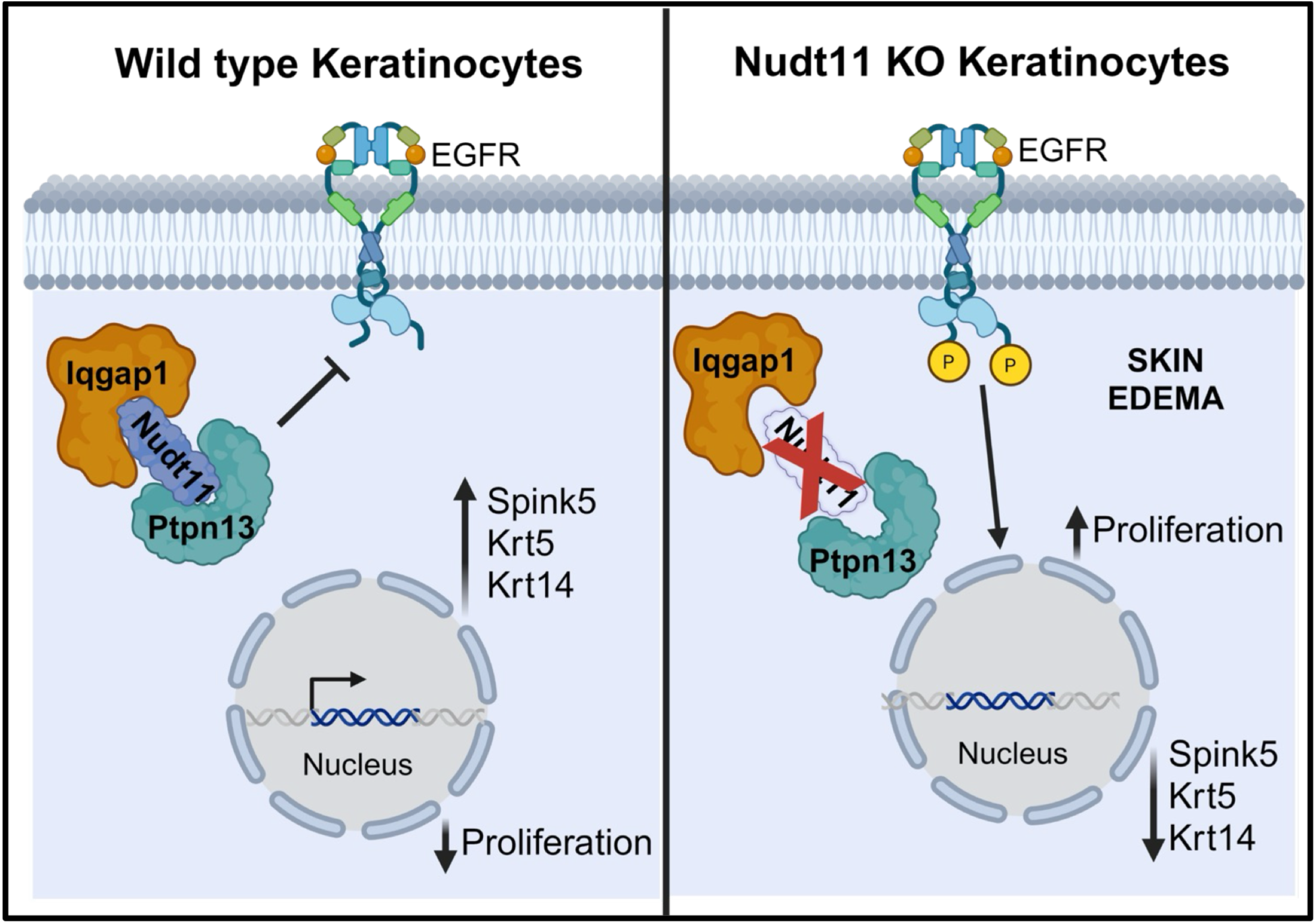
Proposed mechanistic model of NUDT11’s non-canonical role as a structural regulator of epidermal homeostasis. Schematic diagram illustrating the role of NUDT11 in maintaining normal keratinocyte homeostasis. In wild-type cells (left), NUDT11 functions within a complex involving IQGAP1 and PTPN13, potentially regulating EGFR levels, thereby maintaining normal growth and differentiation program via expression of *Spink5, Krt5, Krt14* etc. Upon *Nudt11* loss (right), this signaling network is disrupted, leading to EGFR activation, transcriptional downregulation of differentiation genes, and consequent accelerated cellular proliferation and possible barrier disruption.

## Author Contributions

TKH had full access to all the data in the study and takes responsibility for the integrity of the data. *Concept and design*: SKL and TKH. *Acquisition, analysis, or interpretation of data:* TKH, AT, AK, ZK, and SKL*. Drafting of the manuscript*: TKH, AK and SKL. *Critical revision of the manuscript for important intellectual content*: All authors. *Statistical analysis*: TKH, AK. *Obtained funding*: SKL. *Administrative, technical, or material support*: SKL. *Supervision*: SKL.

## Competing interests

All authors declare no competing interests.

## Acknowledgements

The authors would like to thank a) Glen Animal facility staff and technicians for helping with mouse work, b) Immunophenotyping platform, c) Histopathology platform and d) Molecular and Proteomics platform of the RI-MUHC for their help and support, and e) Dr. David Labbe for providing access to Incucyte S3 machine

## Funding Information

Dr. Loganathan is a recipient of funding for this study from Canadian Institutes of Health Research (CIHR) Project Grant and Montreal General Hospital Foundation. Dr. Loganathan is supported by Canada Research Chairs Program.

## Data and materials availability

All data generated or analyzed during this study are included in this article and its Supplementary Material files. Further enquiries can be directed to the corresponding author.

## Notes

### Competing Interest Statement

The authors have declared no competing interest.

