## Supplementary Figures for "Nudix Hydrolase 10/11 (NUDT10/11) modulates epidermal homeostasis and interacts with IQGAP1 and PTPN13 in skin keratinocytes"

### Indel Spectrum

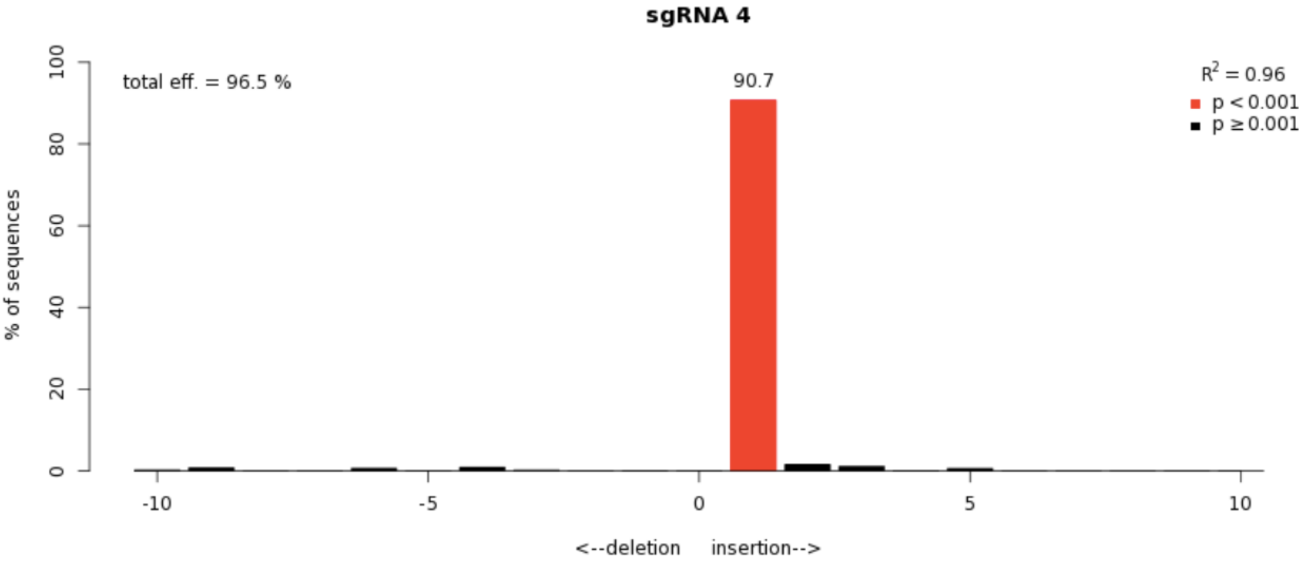


**Supplementary Figure S1**: TIDE analysis of CRISPR-Cas9 knockout efficiency and indel spectrum for Nudt11 sgRNA 4. Indel spectrum and mutation frequency distribution generated by TIDE (Tracking of Indels by Decomposition) analysis following transduction of primary mouse keratinocytes with sgRNA 4 targeting Nudt11. The plot displays the percentage of sequences across deletion (negative values) and insertion (positive values) sizes relative to the unedited reference sequence. sgRNA 4achieves a high total knockout efficiency of 96.5% ($R$^2=0.96), dominated by a major +1 bp insertion allele accounting for 90.7% of total sequences ($p<0.001$, red bar). Minor deletion and insertion variants are indicated by black bars ($p \geq 0.001$).

A)

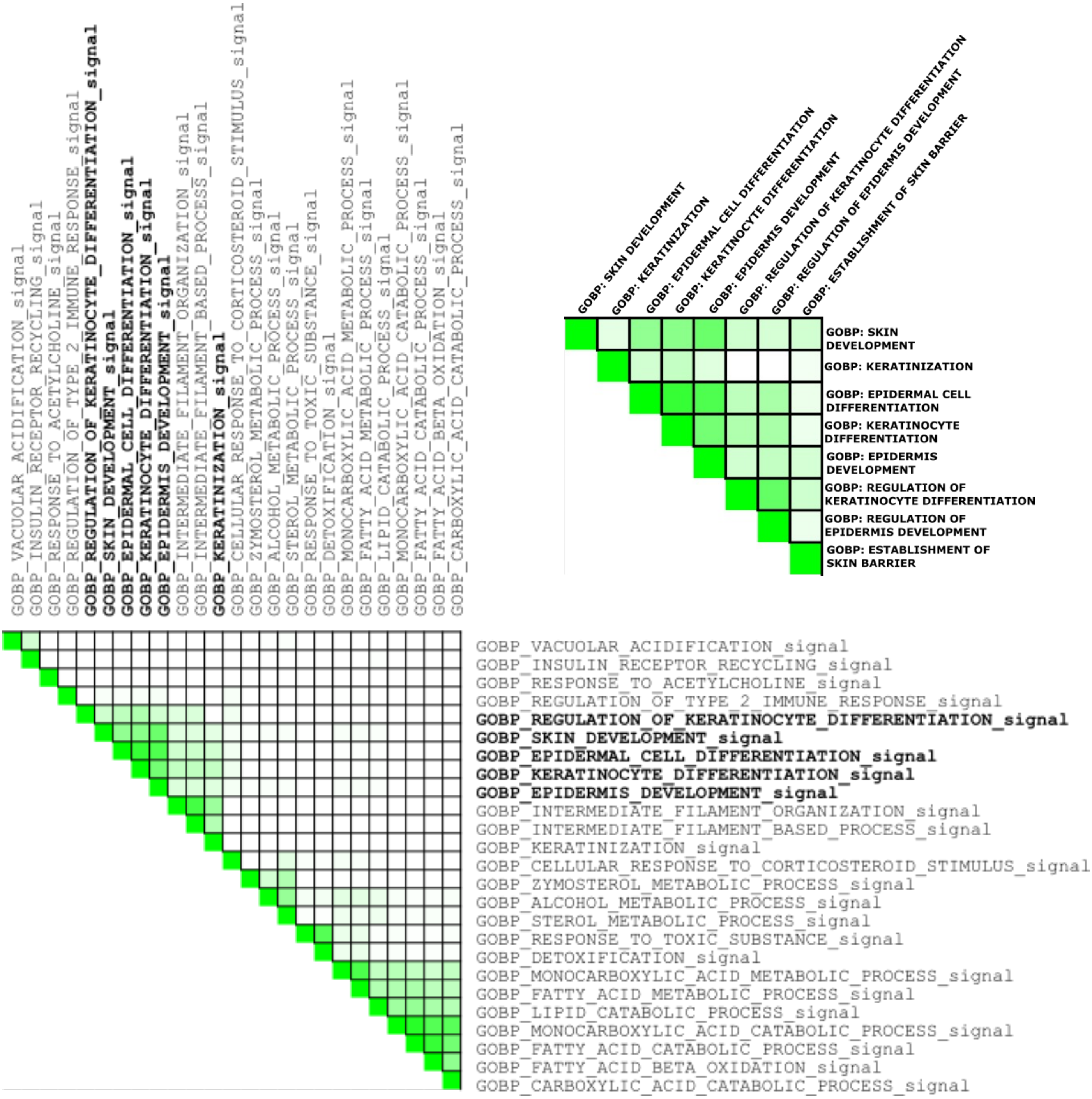



**Supplementary Figure S2**: Leading Edge analysis heatmap of Epidermal related pathways in enriched in KT (vs Nudt11 KO) showing overlap of genes in the top 25 (NES-ve) pathways. Inside: Overlap of genes in the Epidermal related pathways.

**Supplementary Table 1: Nudt11 sgRNA and TIDE primers**

| | |
|---|---|
| Nudt11 sgRNA1 FW | 5’-CACCGCGATCCAGCGGTCGGGGTAG-3’ |
| Nudt11 sgRNA1 RV | 5’-AAACCTACCCCGACCGCTGGATCGC-3’ |
| Nudt11 sgRNA2 FW | 5’-CACCGCAAGATCGAAGATGCCATCA-3’ |
| Nudt11 sgRNA2 RV | 5’-AAACTGATGGCATCTTCGATCTTGC-3’ |
| Nudt11 sgRNA3 FW | 5’-CACCGCCTCGTCCTCGCGCTCGCTG-3’ |
| Nudt11 sgRNA3 RV | 5’-AAACCAGCGAGCGCGAGGACGAGGC-3’ |
| Nudt11 sgRNA4 FW | 5’-CACCGACTCGGCGTGCACGGGCTTG-3’ |
| Nudt11 sgRNA4 RV | 5’-AAACCAAGCCCGTGCACGCCGAGTC-3’ |
| TIDE primer FW | 5’-CTCTCCTCTCCTCTCCTCCAG-3’ |
| TIDE primer RV | 5’-ACATACTAGGGCTCGCTCTCTG-3’ |

### Supplementary Table 2. DNA and protein sequences of Nudt11 used to make constructs and cell line establishment.

| | DNA sequence | Amino acid sequence |
|---|---|---|
| Wildtype Nudt11 | ATGAAGTGCAAGCCGAACCAGACGCGGACCTACGACCCCGAGGGCTTCAAGAAGCGC<br>GCCGCGTGCCTGTGCTTCCGCAGCGAGCGCGAGGACGAGGTGCTGCTGGTGAGCAG<br>CAGCCGCTACCCCGACCGCTGGATCGTGCCGGGAGGGGGCATGGAGCCCGAGGAGG<br>AGCCGGACGGCGCGGCGGTGCGCGAGGTGTACGAGGAGGCGGGAGTCAAGGGGAA<br>GTTGGGCCGCTTGCTGGGCGTCTTCGAGCAGAACCAGGACCGCAAGCACCGGACCTA<br>CGTGTTCGTGCTCACCGTCACCGAGCTGCTGGAGGATTGGGAAGACTCGGTCAGCATC<br>GGCAGGAAGCGCGAGTGGTTCAAGATCGAAGATGCCATCAAGGTCCTGCAGTGCCAC<br>AAGCCCGTGCACGCCGAGTACCTGGAGAAACTGAAGCTGGGCGGCTCCCCTACTAATG<br>GGAACTCGGCCGCCCCGTCCCCGCCAGAGAGCGAGCCCTA | MKCKPNQTRTYDPEGFKKR<br>AACLCFRSEREDEVLLVSSSR<br>YPDRWIVPGGGMEPEEEPD<br>GAAVREVYEEAGVKGKLGRL<br>LGVFEQNQDRKHRTYVFVLT<br>VTELLEDWEDSVSIGRKREW<br>FKIEDAIKVLQCHKPVHAEYL<br>EKLKLGGSPTNGNSAAPSPP<br>ESEP |
| Wildtype Nudt11<br>(codon-optimized) | ATGAAATGTAAACCTAATCAAACCAGGACATATGATCCAGAAGGTTTTAAGAAACGTGC<br>TGCCTGTCTCTGTTTTAGATCCGAACGTGAAGATGAAGTTTTGTTGGTCAGTTCTAGTAG<br>ATATCCAGATAGATGGATTGTCCCCGGTGGTGGAATGGAACCAGAAGAAGAACCTGAT<br>GGAGCCGCCGTCCGAGAAGTCTATGAAGAAGCTGGGGTGAAAGGCAAACTAGGTAG<br>ACTCCTCGGAGTGTTTGAACAAAATCAAGATCGGAAACATAGGACGTATGTGTTTGTCC<br>TAACTGTTACAGAACTACTTGAAGACTGGGAAGATTCTGTTTCCATTGGACGGAAAAG<br>GGAATGGTTTAAAATTGAGGACGCTATTAAAGTTTTGCAATGTCATAAACCTGTCCATGC<br>AGAATATCTTGAAAAGCTCAAACTAGGCGGATCACCCACCAACGGTAATTCCGCAGCAC<br>CAAGCCCACCTGAATCCGAACCTTA | MKCKPNQTRTYDPEGFKKR<br>AACLCFRSEREDEVLLVSSSR<br>YPDRWIVPGGGMEPEEEPD<br>GAAVREVYEEAGVKGKLGRL<br>LGVFEQNQDRKHRTYVFVLT<br>VTELLEDWEDSVSIGRKREW<br>FKIEDAIKVLQCHKPVHAEYL<br>EKLKLGGSPTNGNSAAPSPP<br>ESEP |
| Mutated Nudt11<br>(codon-optimized) | ATGAAATGTAAACCTAATCAAACCAGGACATATGATCCAGAAGGTTTTAAGAAACGTGC<br>TGCCTGTCTCTGTTTTAGATCCGAACGTGAAGATGAAGTTTTGTTGGTCAGTTCTAGTAG<br>ATATCCAGATAGATGGATTGTCCCCGGTGGTGGAATGGAACCAGAAGAAGAACCTGAT<br>GGAGCCGCCGTCCGACAAGTCTATCAACAAGCTGGGGTGAAAGGCAAACTAGGTAGA<br>CTCCTCGGAGTGTTTGAACAAAATCAAGATCGGAAACATAGGACGTATGTGTTTGTCCT<br>AACTGTTACAGAACTACTTGAAGACTGGGAAGATTCTGTTTCCATTGGACGGAAAAGG<br>GAATGGTTTAAAATTGAGGACGCTATTAAAGTTTTGCAATGTCATAAACCTGTCCATGCA<br>GAATATCTTGAAAAGCTCAAACTAGGCGGATCACCCACCAACGGTAATTCCGCAGCACC<br>AAGCCCACCTGAATCCGAACCTTA | MKCKPNQTRTYDPEGFKKR<br>AACLCFRSEREDEVLLVSSSR<br>YPDRWIVPGGGMEPEEEPD<br>GAAVRQVYQQAGVKGKLGR<br>LLGVFEQNQDRKHRTYVFVL<br>TVTELLEDWEDSVSIGRKRE<br>WFKIEDAIKVLQCHKPVHAE<br>YLEKLKLGGSPTNGNSAAPS<br>PPESEP |

**Supplementary Table 3**: List of antibodies and their dilutions used in this study

| Target Protein | Host Species | Catalog # | Supplier | Dilution (WB/IP) |
|---|---|---|---|---|
| **1º HA-tag** | Rabbit | 3724 | Cell Signalling Technology | 1:1000 |
| **1º β-tubulin** | Rabbit | 2146 | Cell Signalling Technology | 1:1000 |
| **1º Gapdh** | Mouse | 51332 | Cell Signalling Technology | 1:1000 |
| **1º Iqgap1** | Rabbit | 29016 | Cell Signalling Technology | 1:1000 |
| **1º Erk1/2** | Rabbit | 9102 | Cell Signalling Technology | 1:1000 |
| **1º Phosho-Erk1/2** | Rabbit | 9101 | Cell Signalling Technology | 1:1000 |
| **1º Egfr** | Rabbit | 4267 | Cell Signalling Technology | 1:1000 |
| **1º Phospho-Egfr** | Rabbit | 3777 | Cell Signalling Technology | 1:1000 |
| **1º Ptpn13** | Goat | AF3577 | R&D Systems | 1:1000 |
| **2º anti rabbit** | Goat | 7074 | Cell Signalling Technology | 1:1000 |
| **2º anti-Goat** | Rabbit | HAF017 | R&D Systems | 1:1000 |

#### Supplementary Table 4: List of qPCR primers

| Gene | FW (5’-3”) | RV (5’-3’) |
| --- | --- | --- |
| *Nudt11* | CAAGCACCGGACCTACGTG | CATCTTCGATCTTGAACCACTCG |
| *Fas Receptor (CD95)* | TATCAAGGAGGCCCATTTTGC | TGTTTCCACTTCTAAACCATGCT |
| *Mmp9* | CTGGACAGCCAGACACTAAAG | CTCGCGGCAAGTCTTCAGAG |
| *Mmp13* | CTTCTTCTTGTTGAGCTGGACTC | CTGTGGAGGTCACTGTAGACT |
| *Kiss1r* | TCACCAATTTCTACATCGCTAAC | CACGCAGCGGGAACACAG |
| *Gapdh* | AGGTCGGTGTGAACGGATTTG | TGTAGACCATGTAGTTGAGGTCA |
